# Movement-induced changes in subthalamic stimulation-evoked recurrent neural activity

**DOI:** 10.64898/2026.12.12.773573

**Authors:** Antonio Franco-Vergara, David Crompton, Leon A. Steiner, Srdjan Sumarac, William D. Hutchison, Alfonso Fasano, Mojgan Hodaie, Andres M. Lozano, Suneil K. Kalia, Luka Milosevic

## Abstract

**Background:** While beta-frequency oscillations are a promising feedback signal for adaptive deep brain stimulation (aDBS), their amplitudes can be attenuated during movement and stimulation. Evoked recurrent neural activity (ERNA), a circuit signature of the basal ganglia indirect pathway, represents a potential complementary biomarker that can be robustly measured during stimulation.

**Objective:** To investigate whether ERNA dynamics are modulated by movement.

**Methods:** Microelectrode recordings were acquired during awake DBS surgeries from eight people with Parkinson’s disease (10 hemispheres). Stimulation was delivered at rest and during finger tapping to characterize movement-related changes in ERNA amplitude and latency.

**Results:** During finger tapping, ERNA peak amplitudes decreased while latencies increased relative to rest.

**Conclusions:** These findings highlight the potential of ERNA as a movement-sensitive neurofeedback signal for aDBS and provide insight into the movement-related dynamics of the basal ganglia indirect pathway during DBS.

## Introduction

Deep brain stimulation (DBS) of the subthalamic nucleus (STN) is an established therapy for managing the motor symptoms of Parkinson’s disease (PD).(1) STN-DBS is conventionally delivered continuously at fixed stimulation settings. In adaptive DBS (aDBS), feedback signals are used to adjust stimulation settings in real time. The most widely investigated approach to aDBS in PD uses the amplitude of beta-band oscillations to regulate stimulation delivery in real time. However, beta oscillations are suppressed by both movement and stimulation,(2) potentially compromising their reliability as a neurofeedback signal.

Evoked recurrent neural activity (ERNA) is a high-frequency (~200–500 Hz) evoked potential signature generated by STN-DBS.(3,4) ERNA is thought to reflect recurrent activation of inhibitory inputs to the STN arising from stimulation-driven engagement of the reciprocal connections between the globus pallidus externus (GPe) and STN; two core nodes of the basal ganglia indirect pathway.(5,6) ERNA has emerged as a promising biomarker for DBS, as its amplitude predicts the clinically selected stimulation contact more accurately than beta power or anatomical localization.(3,7)

We propose that ERNA may serve as a promising neurofeedback signal for aDBS. Given that its amplitude and frequency are modulated by stimulation settings, levodopa,(8) and sleep/wakefulness,(9) ERNA may provide a readout of the functional state of the basal ganglia. A key question that remains, however, is whether ERNA is also sensitive to motor behaviour.

Given that the basal ganglia indirect pathway is involved in the volitional control of movement,(10,11) we hypothesized that voluntary movement would alter ERNA dynamics.

## Methods

### Microelectrode recordings and experimental protocol

Data were acquired from 10 hemispheres of eight individuals with PD undergoing STN-DBS surgery. Demographic and clinical data are available in Table 1. All participants provided informed consent. The study was approved by University Health Network Research Ethics Board.

**Table 1.** Demographics of Participants.

| *Subject* | *Hemisphere* | *Sex* | *Age* | *Disease duration (years)* | *Preoperative - UPDRS III* |  |
|  |  |  |  |  | OFF med | ON med |
|---|---|---|---|---|---|---|
| P1 | H1 | Male | 56 | 12 | 112 | 29 |
| P2 | H2 | Male | 56 | 15 | 34 | 66 |
| P3 | H3 | Male | 63 | 10 | 45 | 12 |
| P4 | H4 | Male | 71 | 13 | 108 | 31 |
| P5 | H5 | Male | 60 | 07 | 70 | 18 |
| P6 | H6, H7 | Male | 50 | 05 | 80 | 22 |
| P7 | H8 | Male | 69 | 06 | 85 | 27 |
| P8 | H9, H10 | Male | 60 | 06 | 54 | 8 |

The methods for microelectrode data acquisition been published previously.(12) Briefly, two microelectrodes (600 μm spacing; 0.2-0.4 MΩ impedances; 16.67 kHz sampling rate) were advanced along the surgical trajectory, each capable of delivering stimulation and acquiring recordings. The stimulation settings were active biphasic (cathodal-first; 0.3 ms per phase; 100 µA; 100 Hz), delivered using an isolated constant-current stimulator (Neuro-Amp1A, Axon Instruments, Union City, USA).

Following 1-2 mm advancement of the microelectrodes beyond the electrophysiologically defined dorsal border of the STN, participants performed a baseline finger-tapping task without stimulation, then a 20 s train of 100 Hz stimulation was delivered at rest, followed by an identical stimulation train during which participants performed the finger-tapping task (Figure 1A).

**Figure 1.**
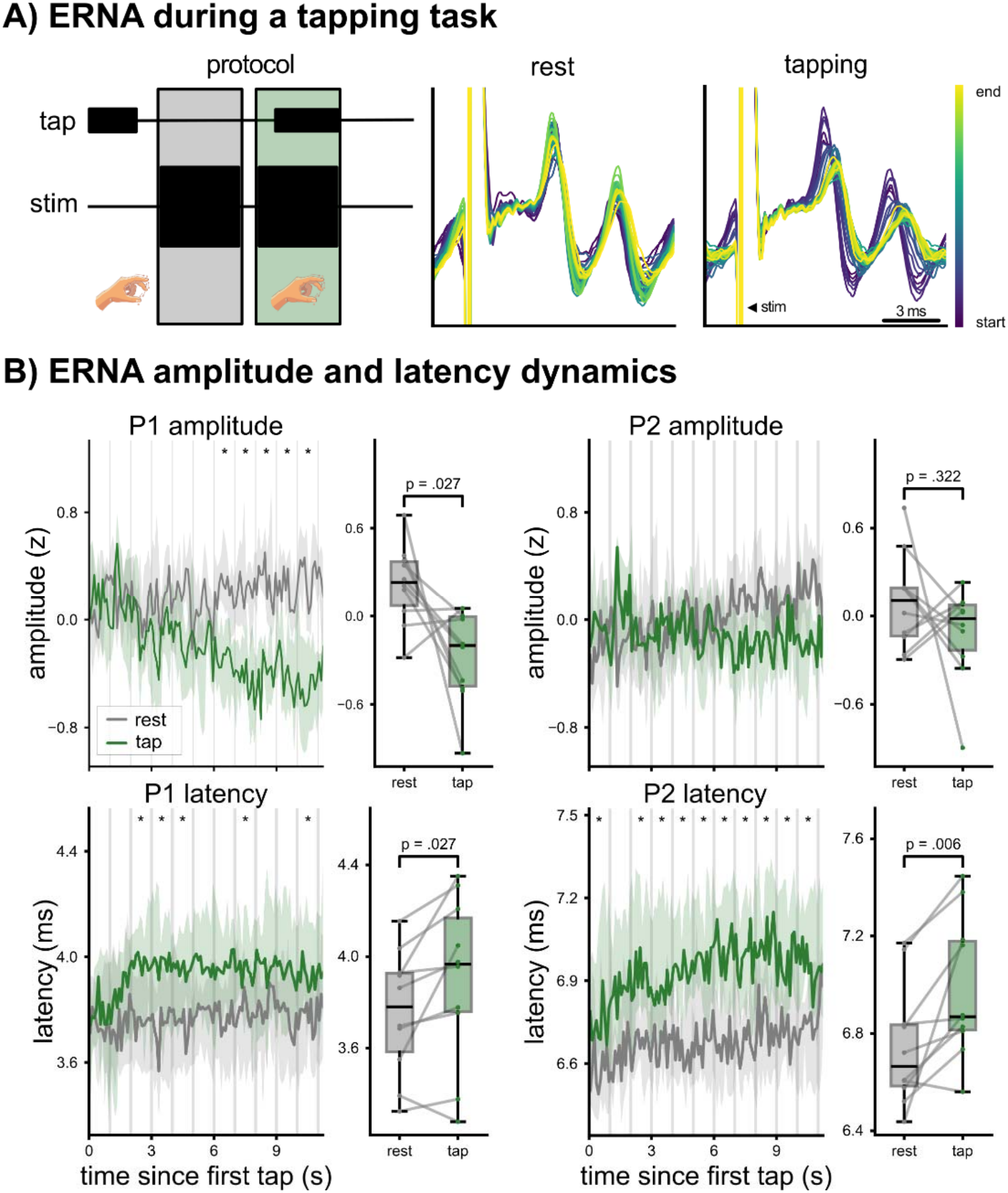
ERNA amplitude and latency dynamics during movement. **A)** Schematic of the experimental protocol: baseline finger tapping was recorded, followed by two stimulation trains, one at rest and one during tapping. Adjacent panels show ERNA waveforms from a representative hemisphere at rest and during tapping; each trace is the mean of 50 consecutive pulses, coloured from the start (dark) to the end (light) of the stimulation train. **B)** Top row: time course of ERNA P1 and P2 amplitude (z-scored within hemisphere) during tapping (green) and at stimulation index-matched pulses at rest (gray), aligned to tapping onset over the time period common to all hemispheres (0–11.23 s); median of 100 ms bins, IQR [25 – 75]. Vertical lines indicate 1 second epochs used to evaluate tap-rest differences. Asterisks mark epochs where tapping differed significantly from rest (Benjamini-Hochberg corrected). The boxplots show tap-rest paired differences within each hemisphere. Bottom row: same analysis for ERNA P1 and P2 latencies.

Tapping events were recorded using keyboard presses, and hand movements were monitored using the scalar sum of the three axes of an accelerometer (Crossbow Technology).

### Feature extraction and statistical analyses

The amplitudes of the first and second ERNA peaks (P1 and P2) were measured offline as the voltage difference between each peak and the inter-peak trough. Amplitudes were z-score normalized within each hemisphere across all inter-stimulus intervals (ISIs) from both stimulation trains. The corresponding peak latencies (L1 and L2) were measured relative to the onset of each stimulation pulse.

To control for the temporal evolution of ERNA during sustained stimulation,(5) comparisons between tapping and rest were made across index-matched stimulation pulses. For each ERNA measure (P1, P2, L1, and L2), differences between conditions were averaged within each participant and tested against zero using a Wilcoxon signed-rank test.

To characterize the time course of movement-related ERNA modulation, data were aligned to tapping onset and divided into eleven consecutive 1-s epochs, corresponding to the longest period common to all hemispheres (11.23 s). ERNA measures were averaged within each epoch and compared between tapping and index-matched rest using Wilcoxon signed-rank tests, with Benjamini-Hochberg correction across the 11 epochs.

Differences are reported as medians and interquartile ranges (IQRs), with effect sizes calculated as 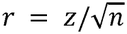, where *z* is the standardized Wilcoxon test statistic obtained from the normal approximation and *n* is the number of independent, nonzero paired differences.

## Results

When averaged across the entire tapping period (Figure 1B; box-and-whisker plots), P1 amplitude across the ten hemispheres was significantly lower during tapping compared to index-matched rest pulses (median difference = −0.43 z, IQR = [-0.78, −0.07]; z = −2.19, p = .027, r = −0.69; Figure 1B). No significant difference was observed in P2 amplitude (median difference = −0.19 z, IQR = [-0.47, 0.30]; z = −1.07, p = .322, r = −0.34). Both L1 and L2 latencies were significantly longer during tapping compared to index-matched rest pulses (L1: median difference = +0.10 ms, IQR = [0.05, 0.17]; z = 2.19, p = .027, r = 0.69; L2: median difference = +0.22 ms, IQR = [0.12, 0.30]; z = 2.60, p = .006, r = 0.82).

Epoch-wise comparisons revealed the temporal evolution of movement-related ERNA modulation (Figure 1B; time-series plots). P1 amplitude was significantly lower during tapping at 6-11 s following tapping onset (median differences −0.53 to −1.01 z; corrected p = .013), while L1 latency was significantly longer, at 2-5 s, 7-8 s and 10-11 s (median differences +0.10 to +0.12 ms; corrected p = .036 to .043). No epoch reached significance for P2 amplitude (lowest corrected p = .215). L2 was longer in 10 of 11 epochs, all except 1-2 s (median differences +0.18 to +0.29 ms; corrected p = .011 to .030). Statistically significant epochs are denoted by asterisks in Figure 1B.

## Discussion

We demonstrate that ERNA is sensitive to voluntary movement, with finger tapping eliciting a reduction in amplitude and an increase in latency relative to rest. Together with its previously demonstrated sensitivity to stimulation settings, dopaminergic medication, and sleep-wake states,(8,9) our findings further support the notion that ERNA may be a promising readout of the functional state of the basal ganglia.

If ERNA peaks reflect stimulation-evoked GPe-to-STN inhibition,(5,6) the reduction in amplitude during movement may reflect weaker or less synchronous recruitment of inhibitory GPe inputs to the STN, while the concurrent increase in latency may reflect altered recruitment of these inputs and prolonged transmission through the recurrent GPe-STN circuit. At face value, the reduction in evoked GPe inhibition during movement appears counterintuitive relative to the framework of the classical basal ganglia rate model, whereby reduced GPe output disinhibits the STN, increasing inhibitory GPi output, and consequently suppressing movement. However, a reduction in stimulation-evoked GPe-to-STN inhibition does not necessarily imply a reduction in endogenous GPe output. Several mechanisms may account for the observed attenuation of ERNA during movement.

Movement-related increases in cortical activity may exacerbate DBS-induced synaptic depression of cortico-STN inputs,(13) thereby reducing STN-mediated excitatory drive to the GPe and weakening recurrent GPe-STN inhibition.(14) Alternatively, movement-related increases in cortical activity may enhance excitatory synaptic transmission within the STN, thereby partially counteracting the GPe-mediated inhibitory field potentials (and thus, ERNA amplitude) without necessarily weakening GPe inhibition. These mechanisms are not necessarily mutually exclusive, and disentangling their relative contributions would require pathway-specific investigations beyond the scope of extracellular field potential recordings alone. A particularly intriguing possibility, however, is that movement-related cortical activity may enhance striatal inhibition of GPe neurons. This is consistent with evidence demonstrating concurrent activation of the direct and indirect pathways during movement initiation,(15) suggesting that these pathways serve complementary rather than opposing roles in movement control. Increased striatal inhibition of GPe may reduce the recruitability of the recurrent GPe-STN circuit, potentially accounting for both the attenuation of ERNA amplitudes and increases in latency.

In terms of clinical implications, while evidence for aDBS in PD comes primarily from studies leveraging subthalamic beta activity,(16–19) alternative feedback signals and control strategies are being explored to better capture fluctuations in symptom severity or motor state.(20–25) However, these approaches typically require complex / computationally intensive signal processing algorithms(20,21) and/or additional implanted electrodes.(22–25) An attractive feature of ERNA is that it can be recorded directly from the therapeutic stimulation site during ongoing DBS, providing circuit-level information without the need for additional implanted components.(4,26,27) Its sensitivity to both stimulation parameters and the functional state of the basal ganglia may lend itself to continuously adaptive stimulation strategies, whereby stimulation parameters are dynamically titrated using circuit-informed feedback. Similar approaches have previously been demonstrated feasible in spinal cord stimulation, where stimulation is adapted based on evoked-potential activity.(28) However, the relationship between the dynamical modulation of ERNA with clinical benefit remains to be established.

Several limitations of the current study must be acknowledged. First, stimulation at rest preceded stimulation during tapping, and thus, an order effect cannot be excluded. However, stimulation trains were separated by a stimulation-free interval to allow recovery, and ERNA dynamics were compared across index-matched stimulation pulses to mitigate this potential confound. Second, recordings were acquired intraoperatively using microelectrodes in a relatively small cohort (n = 8; 10 hemispheres) in the OFF-medication state. Generalizability to chronic DBS and different medication states remains to be established. Finally, rest and tapping may differ in arousal and attention, and ERNA is known to be sensitive to arousal state.(9) Incorporating measures of arousal and electromyography in future studies may help distinguish movement-related modulation of ERNA from non-motor influences.

Our findings underscore the potential of ERNA as a circuit-informed feedback signal for aDBS. The movement-related modulation of ERNA also provides insight into the dynamics of the basal ganglia indirect pathway during voluntary movement under DBS, informing both our understanding of human basal ganglia physiology and the development of adaptive stimulation strategies.

## Acknowledgements

This investigation was supported by the Natural Sciences and Engineering Council (NSERC) RGPIN-2022-05181 (L.M.); the Canadian Institute for Health Research (CIHR) PJT 191880 (L.M., S.K.K., A.F.); and Secretaría de Ciencia, Humanidades, Tecnología e Innovación (Secihti, formerly CONACYT) Becas de Posgrado en el Extranjero - Doctorados en Ciencias y Humanidades 2022 (A.F-V.).

## Data Availability Statement

The experimental data supporting the findings of this study are openly available at the following URL/DOI: https://doi.org/10.5281/zenodo.25132387

